# Behavioral and neural signatures of sense of agency with naturalistic action-outcome contingencies

**DOI:** 10.64898/2026.12.18.775107

**Authors:** María da Fonseca, Tia Pihač, Valérian Chambon, Alexandre Hyafil

## Abstract

The sense of agency (SoA) refers to the experience of controlling our environment through our actions. When the predicted outcomes of one’s actions do not match the observed outcomes, a reduction in SoA is experienced. While neural markers associated with detecting such mismatch have been identified, prior studies relied on overly simple associations between actions and outcomes, such as a button press triggering a perceptual feedback. Whether similar mechanisms are at play in more ecological conditions whereby contingencies between actions and outcomes are more complex and outcomes are often significantly delayed, has yet to be tested. Moreover, it is not clear whether these neural markers relate to the loss of SoA, specific to self-generated actions, or rather some generic evaluations of action-outcome congruency. Here we tested the behavioral and neural mechanisms underlying SoA in a novel task where subjects drew complex symbols and later judged the authorship of a parametrically distorted representation of their drawing. We contrasted active and passive conditions where subjects judged whether the displayed image corresponded to their own drawing, or whether it corresponded to an image drawn in front of them by some external agent, respectively. We introduce a novel signal-detection-theory regression model that tears apart in attribution judgments the impact of different factors on the sensitivity of participants to the action-outcome mismatch, and on a general bias towards self-attribution. We found that attribution judgments depended lawfully on the level of distortion between the original and displayed drawing (i.e. action-outcome mismatch), as predicted by the comparison model of SoA. Interestingly, feedback on drawing quality affected not only the tendency to self-attribute, following a self-serving bias, but also the impact of the distortion on attribution judgments. Finally, using EEG, we identified a long-lasting evoked component emerging 250 ms after displaying the image outcome, which was selectively elicited when participants detected that the drawing differed from the one they had drawn. The specificity to self-generated actions suggest that these markers reflect a loss of SoA. Altogether, our results picture a coherent view of computational and neural mechanisms subserving the sense of agency in ecological conditions.

## Introduction

The sense of agency (SoA) refers to the subjective experience of being the initiator of one’s own actions and their outcomes, a fundamental aspect of human volition and self-awareness (Haggard, 2017; Moore, 2016). This cognitive process underpins our ability to distinguish self-generated actions from those caused by external agents, shaping our interactions with the environment. Beyond its role in everyday behavior, alterations in SoA have been implicated in psychiatric conditions characterized by disturbances of the self, including schizophrenia-spectrum disorders, and may contribute to symptoms such as hallucinations, delusions, and abnormal self-attributions of action. Understanding the neural mechanisms underlying SoA has been a focus of cognitive neuroscience, with studies employing various neuroimaging techniques, including electroencephalography (EEG), functional magnetic resonance imaging, and transcranial magnetic stimulation, to uncover the brain regions and processes involved (David et al., 2008; Zito et al., 2020).

Sense of agency emerges retrospectively during behaviour by comparing the expected consequences of one’s own actions with their actual outcomes (Blakemore et al., 2000; Frith et al., 2000; Haggard, 2017; Linser & Goschke, 2007; Sato, 2009). A large mismatch between expected and observed outcomes likely indicates that these outcomes were not caused by the subject’s actions, and consequently attenuate the sense of agency. Accordingly, numerous studies have found that artificially altering the outcome of subject actions (e.g. by delaying the outcome or introducing some physical distortion) lowers the sense of agency reported by subjects (David et al., 2007; Farrer et al., 2008, 2013; Kühn et al., 2011). At the neural level, the posterior parietal cortex (PPC), in particular the inferior parietal lobule and angular gyrus, plays a key role in detecting mismatches between intended and actual action outcomes (Farrer et al., 2008; Farrer & Frith, 2002; Nahab et al., 2011; Zito et al., 2020). On top of this retrospective process, the angular gyrus also contributes to a prospective component of the sense of agency during action selection (Chambon et al., 2013, 2015).

The detection of mismatches between predicted and observed action outcomes is accompanied by characteristic event-related potentials visible in EEG recordings. In particular, violations of expected action consequences have been associated with enhanced P300 responses, especially over centro-parietal regions, consistent with the involvement of parietal structures in agency attribution (Bednark & Franz, 2014; Kühn et al., 2011; Wen et al., 2017). These components are thought to reflect the evaluation of action outcomes and the updating of internal predictions when observed events deviate from expectations. Importantly, most EEG studies of agency have relied on highly simplified action–outcome contingencies, leaving open the question of whether similar neural signatures emerge when agency judgments involve more complex and naturalistic actions.

Agency judgments are not determined solely by the correspondence between expected and observed outcomes. Subjects have also been found to deviate systematically from this normative model of agency judgements (Linser & Goschke, 2007). For example, subjective SoA reports can be biased by the valence of the outcome following a self-serving bias, such that they are more prone to attribute agency over an outcome if it is positive, and less if it is negative (Bandura, 1999; Beyer et al., 2017). Surprisingly, the valence of the outcome of the previous outcome also biases SoA judgments towards more self-attribution (post-error agency boost; (Di Costa et al., 2018). Finally, participants tend to associate more often an outcome with a previous action if they performed this action, compared to when someone else did (Farrer et al., 2013). These factors may alter the sense of agency either by changing the sensitivity to action-outcome mismatch, and/or by changing the criterion for accepting an outcome as self-generated. Active control may alter the weighting of evidence itself: actions can sharpen sensory representations of expected outcomes, prior choices can selectively increase the weight assigned to choice-consistent evidence, and control over evidence sampling can enhance evidence processing (Appelhoff et al., 2022; Talluri et al., 2018; Yon et al., 2018). Alternatively, control may act primarily by shifting prior beliefs or the decision criterion while leaving evidence sensitivity unchanged (Weiss et al., 2021). Separating sensitivity from criterion is therefore essential for determining whether active control changes how evidence is processed or how that evidence is translated into an agency attribution.

Existing experimental paradigms, however, provide limited leverage to distinguish between these possibilities. Most previous studies have relied on very simple tasks where one stereotypical motor movement (e.g. a button press) is immediately followed by a simple sensory outcome (e.g. a beep or a flash). In these conditions, the brain’s forward model can easily predict the outcome following each motor action. This contrasts starkly with the rich behavioural repertoire we compose from in our daily lives with complex contingencies between actions and outcomes and often long temporal delays (from seconds to months) between them. It is currently unknown whether the same computational and neural mechanisms subserve retrospective judgments about agencies in these more naturalistic settings. A second limitation of previous EEG studies is that they rarely included closely matched passive conditions in which participants evaluated the outcomes of another agent’s actions. As a result, it remains difficult to determine whether the reported neural signatures reflect a general sensitivity to action-outcome mismatches or specifically to the retrospective component of SoA, which emerges only following self-generated actions. These limitations are particularly important because researchers have traditionally contrasted feeling of agency, an automatic process emerging only for simple immediate motor-to-outcome correspondence, with judgment of agency, an explicit and reflective process assessing the causality of one’s behaviour on their environment (Haggard & Tsakiris, 2009; Moore, 2016; Synofzik et al., 2008, 2013).

Here we introduce a drawing-attribution paradigm for studying SoA under more naturalistic action-outcome contingencies. Participants reproduced target symbols with a fingertip on a touchscreen and then judged whether a displayed drawing corresponded to the drawing made by the target agent. In active trials, the target agent was the participant, whereas in a closely matched passive condition, it was a computer-controlled “ghost” whose drawing participants observed. We included this passive condition where subjects performed attribution judgments about the actions of another agent (and not themselves) (Farrer & Frith, 2002) allowing us to identify behavioral biases and neural signatures specific to judgments of agency over one’s own actions. By systematically varying the distortion applied to the displayed drawing, we used signal detection theory to dissociate (1) the sensitivity of attribution judgments to drawing similarity from (2) the criterion for accepting the drawing as belonging to the agent. This parametric manipulation of distortion further allowed us to determine whether active control and outcome valence influence agency by changing sensitivity to mismatch, the criterion for self-attribution, or both. Concurrent EEG recordings allowed us to identify neural responses to detect mismatches, consistent with retrospective agency relying on a comparison between expected and observed outcomes, as identified in simpler paradigms. We further asked whether the behavioral and neural signatures of action-outcome evaluation in this complex task would be similar to those found in simpler paradigms involving stereotypical movements, and whether these signatures would be specific to the evaluation of the consequences of one’s own actions. We predicted that attribution would increase monotonically with drawing similarity in both conditions. A sensory-sharpening account would predict greater sensitivity in active than passive trials, whereas a criterion-based account would predict a shift in the acceptance criterion. We further predicted that mismatch-related P3 responses would be selectively enhanced when participants evaluated the consequences of their own actions.

## Materials and methods

The detailed procedures are outlined in our published protocol (da Fonseca & Hyafil, 2024).

### Participants

Twenty-five adult participants (12 female, 12 male and 1 non gender person) with a median age of 23 y.o. (range = [18, 42] y.o.) performed the experiment. All participants had normal or corrected to normal vision, and provided written informed consent. EEG data from four participants were excluded due to bad EEG signals resulting in twenty-one participants (10 female, 10 male and 1 non-binary) with a median age of 23 y.o. (range 18-42). The study was approved by the Comisión de Ética en la Experimentación Animal y Humana de la Universitat Autònoma de Barcelona (reference CEEAH 6290).

### Apparatus and data acquisition

Participants interacted with a touch-screen monitor (Wacom all-in-one) positioned approximately 40 cm away, using their dominant hand. Stimuli were presented via a custom made JavaScript code hosted on the Jatos platform (Lange et al., 2015). Electroencephalography (EEG) data were recorded at 512 Hz using an antiCAP with 32 electrodes (10-20 montage), a BrainAmp amplifier, an online reference at FCz, and a ground electrode at Fpz. Event triggers were sent from the browser to the EEG system via an Arduino Uno device (see Fig. 1A).

**Figure 1.**
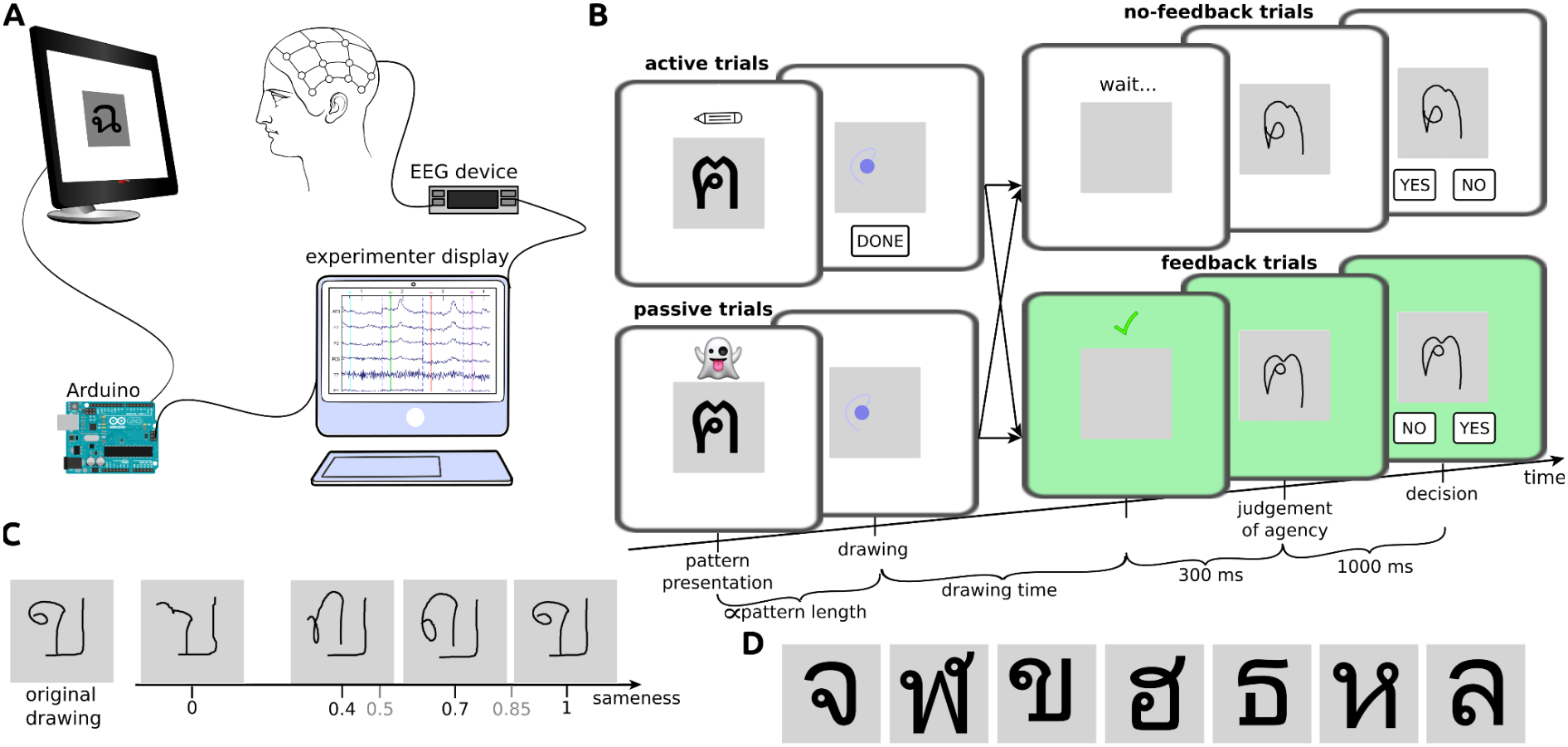
A. Experimental setup. **B.** Time-flow of each trial type: pattern presentation (different for active vs. passive trials) was followed by a drawing period, a feedback period (or waiting period), and finally presentation of the distorted drawing with agency judgment. **C.** Example drawings of the same original drawing to which various levels of distortion are applied (by increasing sameness, i.e. decreasing distortion). **D.** Example target characters from the Thai alphabet.

### Overview of the experimental design

Participants completed a demographic questionnaire (age, gender, education, lens use) before receiving on-screen instructions about the self-attribution task explaining that they would briefly view and memorize visual patterns. During the task, on each trial, participants were asked to either draw a visual pattern or watch someone drawing it, and then assess whether a displayed drawing corresponded to the pattern that had just been drawn. The task comprised 264 trials divided equally into *Active* (participant-drawn) and *Passive* (computer-drawn) conditions. The experiment was structured into 6 blocks, each containing 44 trials, lasting approximately 60 minutes, with participants free to take short breaks between blocks to reduce fatigue. Participants received feedback regarding the precision of the drawing in a subset of trials: there were 56 *feedback trials* for both active and passive conditions, and 76 *no-feedback trials* for both active and passive conditions. Experimental conditions (passive vs. active, feedback vs. no-feedback) were randomly ordered. A fraction number (e.g. ‘10/44’) laid out at the top of the screen marked the current trial of the experiment, and the approximate time duration of the current stage was also displayed.

At the start of the task, general instructions informed participants as follows (translated here from Spanish): “Sometimes you will draw 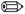 and sometimes the ‘ghost’ will draw 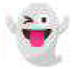. An evil character 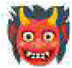 might sometimes swap the resulting drawing for another. We will ask you about the authorship of the drawing.” Before the main task, participants completed 6 practice trials that gradually exposed the different conditions to familiarize themselves with the task, involving drawing Devanagari characters on a touchscreen and identifying authorship.

#### Active trials

In each trial (Figure 1B), one of 44 characters from the Thai alphabet was displayed for a duration proportional to character length (between 790 ms and 3950 ms) on a middle gray background. We selected curvy characters where the distortion we applied worked better; see examples in Figure 1D. Post hoc questionnaires at the end of the experiment confirmed participants did not identify the symbols as Thai letters. After the character display, the participant reproduced the character with their fingertip on the touch screen. A blue dot indicated the current location of the fingertip, but the full trace of the drawing was not shown. Participants pressed a button after they finished drawing. In feedback trials, a green or red screen was then presented for 300 ms, indicating accurate and inaccurate drawings, respectively. In no-feedback trials, a simple screen with an indication to wait was presented instead, also for a duration of 300 ms. Then a representation of the drawing appeared on the screen (with a non-linear distortion, unbeknownst to the participant, see below) with the question “Is this the drawing you made?” placed above. In feedback trials, the color indicative of the accuracy remained visible around this canvas. One second later, Yes/No buttons appeared on the screen, and participants indicated by pressing one of them if they believed that the drawing corresponded to their own (“Yes” button) or to that of another participant (“No” button). The associations between options (“yes” vs “no”) and their location on screen (left vs right) were randomly chosen for every trial to avoid anticipation of the motor response during this 1000 ms interval. The options disappeared as soon as the participant responded, and the following trial started immediately with the header, followed 500 ms later by the next pattern.

#### Drawing distortion

The drawing displayed to the subject was obtained by applying a distortion to the trace drawn by the participant (in active trials) or the computer (in passive trials). To distort the trace, we first computed instantaneous velocities of the recorded trajectories in the 2D plane by differentiating the position of the fingertip at one frame with the position at the previous frame. We then distorted this time series of instantaneous velocities by corrupting each data point with zero-mean gaussian noise (with distortion level *d* as the standard deviation). Distortion levels were randomly selected from six values (0, 0.2, 0.4, 0.6, 0.8, 1.3), where 0 indicated no change and higher values increased distortion magnitude. The first 5 distortion levels were presented 14 times in each condition, while the maximum distortion level (1.3) was presented 8 times. We excluded distortion values above 0.6 in feedback trials to maintain realism and avoid presenting overly distorted drawings when providing positive feedback. For data analysis, we define a variable called “sameness” to represent the degree of similarity between the stimulus and the original, undistorted image. Sameness is calculated as *s = (d_max_ − d) / d_max_*, where *d_max_* = 1.3 was the maximum distortion level. The sameness value is thus bounded between 0 (maximal distortion) and 1 (no distortion; see Figure 1C).

#### Passive trials

We informed the participants that in a subset of trials (that we call *passive trials*), drawings would be performed by a ‘ghost’ instead of the participant. In passive trials, following the presentation of the target symbol, the drawing was executed by the computer program rather than the participant, i.e. the blue point moved following the “ghost” drawing. As in active trials, the full trace was not revealed. A ghost emoticon was presented above the frame during the drawing to indicate to participants that they should only view and not draw. The ghost drawing was obtained by applying a small distortion (*d*=0.2) to the template trace. Following the same timeline as in active trials, we then either presented a feedback screen (either green or red, in passive feedback trials; 56 trials) or a waiting screen (passive no-feedback trials; 76 trials). In passive feedback trials, positive or negative feedback was chosen randomly. Then a distorted version of the ghost drawing appeared, along with the question “Is this the drawing made by the ‘ghost’?” and *Yes* and *No* buttons appeared one second later, which was a moment for a participant to decide and press the button.

#### Drawing accuracy

We computed the performance on drawings in active trials through the difference between the target and the drawing using a modified version of the MobileNet V2 convolutional neural network (Sandler et al., 2018) trained offline with synthetic images. Specifically, we built a dataset of 450562 28-by-28 grayscale images (1024 for each of the 44 included Thai characters), where each image is generated by distorting the original character with a distortion level sampled from the (1.1, 1.7) interval (with truncated exponential distribution). We then trained a MobileNetV2 network to classify the character identity from this dataset. During the task, we converted the participant’s drawing (prior to applying the distortion) into a 28-by-28 pixels image which we input into the trained convolutional network. We defined the value of the output unit corresponding to the displayed symbol (prior to applying softmax) as network *activation*. This continuous value indicates the degree of similarity between the drawing and the presented symbol. We used onnx to read the trained model from javascript and performed the prediction online. We realized that this activation value had idiosyncratic biases for each character. We corrected for this bias by computing the activation average for each symbol from a set of 7 pilot participants (132 trials each) and removing this average from the activation of each drawing. Feedback on drawing (in feedback trials) was based on a threshold: drawings that yielded an activation value above this threshold were classified as correct, while drawings with lower activation values were classified as incorrect. We adjusted the activation threshold to exert positive or negative feedback with a staircase procedure (starting with zero activation) that ensured that more than half of the trials displayed positive feedback to keep the participants motivated.

#### Scoring

Participants received financial compensation of €5 per 30 minutes of participation. Additionally, the top 30% of participants, based on performance on the drawing task and attribution judgements, received a bonus of €10 as an incentive to enhance motivation. The score was derived by aggregating correct responses, defined as trials where participants selected “Yes” for drawings with a distortion level below 0.75, “No” for drawings with a distortion level above 0.75, and the amount of trials where participants received positive feedback.

### Behavioral modelling

In signal detection theory, a binary response is obtained by comparing a noisy estimate of the stimulus feature *s* (here “sameness”) with a given threshold *θ*. The probability of responding *yes* is then given by *p*(*yes*) = Φ(λ(*s* − θ)) where *Φ* is the cumulative normal distribution, and *λ* is the sensitivity, or inverse of the standard deviation of the noise. If we assume these two parameters to be constant across trials, then they can be estimated using a simple probit regression model *p*(*yes*) = Φ(*w*_1_ *s* + *w*_0_) and then identifying

λ = *w*_1_ and θ =− *w*_0_ /*w*_1_ (see also Farrer, 2013). We used this method to estimate psychometric curves in Figure 2B. Here we introduce a modelling approach that allows regressing both the sensitivity and threshold against a set of variables including: an intercept, feedback (+1 if positive, -1 if negative, 0 if no feedback), previous error (binary variable; true only if previous and current trials are both active or both passive, and if a negative feedback was given on the previous trial), drawing difficulty (target character length, z-scored) and drawing precision (output of the convolutional network, z-scored). The regressor for previous error was introduced to capture the increase in sense of agency following an error, or post-error agency boost (Di Costa et al., 2018). This model belongs to a family of nonlinear regression models called Generalized Unrestricted Models (Adam & Hyafil, 2020) and was estimated for each subject using the GUM Matlab toolbox (https://github.com/ahyafil/gum). Model estimation included L2-regularization, where the hyperparameters setting the penalty separately for sensitivity parameters and threshold parameters were selected using grid-search based on cross-validated log-likelihood. We excluded trials where reaction time exceeded 8 seconds, and where the drawing time exceeded 15 seconds from all analyses. Following model fitting we computed t-tests for estimated parameters across participants. We treated the test for the difference of baseline sensitivity and baseline threshold between active and passive trials as confirmatory, as they tested the alternative hypotheses for the impact of active control on SoA judgments. All other tests were considered exploratory and thus corrected for multiple comparisons using FDR correction.

**Figure 2.**
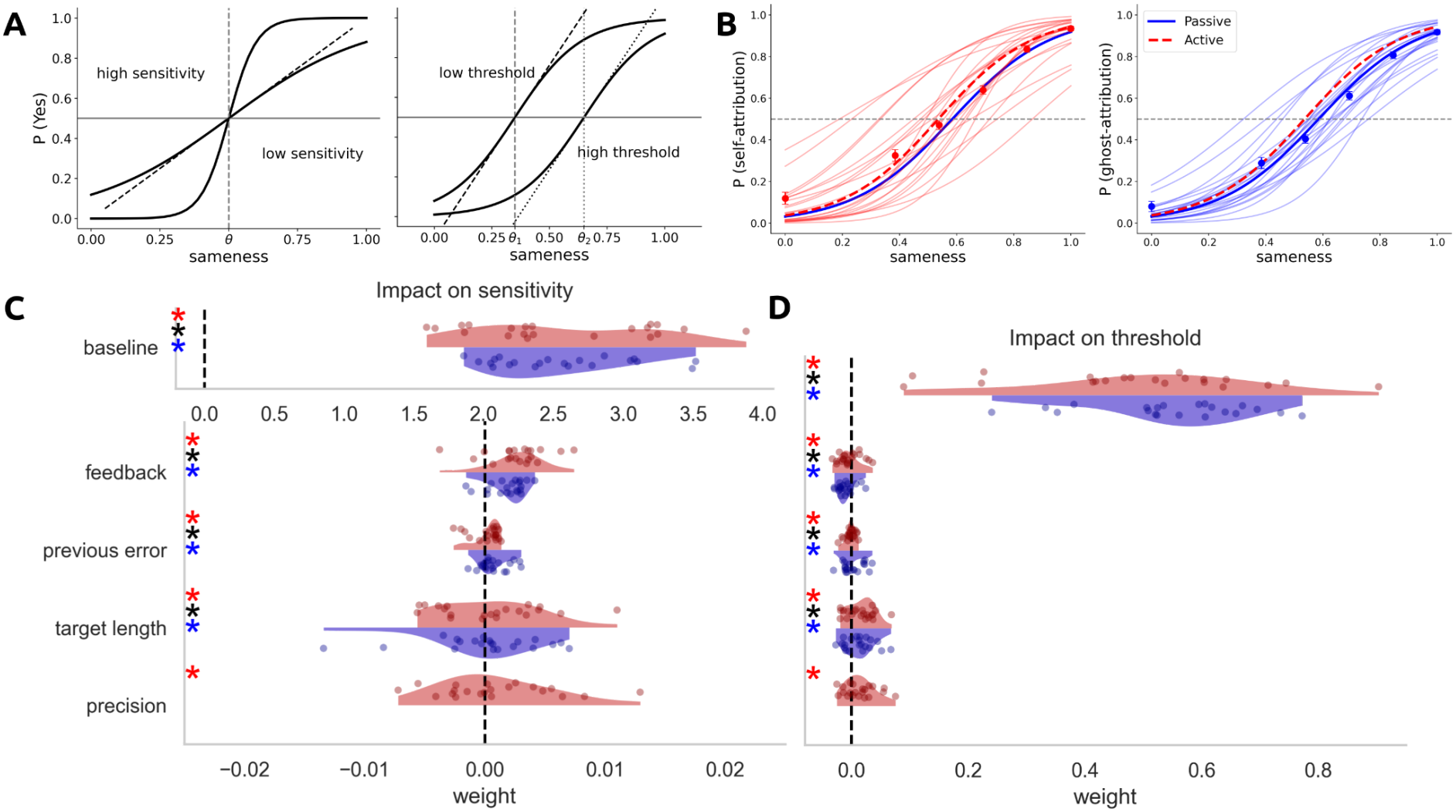
Psychometric curves. Role of sensitivity and decision boundary. **A.** Illustration of psychometric curves with high/low sensitivity (left) and high/low threshold (right). **B.** Individual participant psychometric curves (thin lines) in active (left panel) and passive trials (right panel). Group averages (n=25, bold lines) for active (red) and passive (blue) trials are repeated on both panels to facilitate comparison. Points denote the average values for each of the 6 sameness values, with error bars for standard error of the mean. **C, D.** Distribution of parameters showing the influence of each regressor on decision threshold (C) and sensitivity (D), in signal detection theory regression models. Each dot represents one participant. Red: active condition; blue: passive condition. Blue/red asterisks indicate statistically significant weights across participants for passive/active conditions respectively (two-sided t-test with FDR correction).

### EEG pre-processing

EEG data from each participant were pre-processed using the FieldTrip toolbox (Oostenveld et al., 2011). Preprocessing began with the identification and removal of artifacts from raw continuous data. Minor muscle noise, inherent to the hand-movement-based paradigm, was typically retained unless it severely compromised data integrity. Bad channels were flagged during initial inspection, excluded, and later interpolated. A high-pass finite impulse response (FIR) filter (1 Hz cutoff, order 826, Hamming window) was bidirectionally applied to eliminate low-frequency drift while preserving phase integrity. The filtered data were then re-referenced to the average of all electrodes and decomposed into 20 independent components using ICA. Components were inspected via topoplots and power spectra to distinguish sources, including eye blinks, lateral eye movements, muscle activity, line noise, channel noise, and neural signals. Eye-movement-related components were consistently removed, whereas muscle-related components were retained unless excessively disruptive. Channel-specific and line noise components were also eliminated. A subsequent low-pass filter at 60 Hz was applied post-ICA to further attenuate residual line noise. Following ICA, the cleaned data were segmented into epochs aligned to the onset of the presentation of the distorted drawings for extraction of event-related potentials (ERPs). Previously excluded bad channels were interpolated into the final dataset. Four participants were removed from ERP analysis due to excessive muscle and physiological artifacts (e.g., sweat-induced noise).

### EEG statistical analysis

Given previous evidence linking self-referential processing to the P300 component (Knyazev, 2013), we focused our analyses on two time windows encompassing the P3a (250–350 ms) and P3b (300–600 ms) subcomponents. Following previous studies on the electrophysiological correlates of agency judgments (Chambon et al., 2013, 2015), we first examined activity at electrode P3. To complement this hypothesis-driven analysis, we also identified task-sensitive scalp regions in a data-driven manner. For each time window, we fitted a linear mixed-effects model independently at every electrode (*EEG ∼ task × response + (1|participant)*) and extracted the β coefficient associated with the main effect of task. Electrodes showing significant task effects (*p* < 0.05) within each time window were used to define the corresponding region of interest (ROI).

For visualization purposes, ERPs for each participant were extracted separately for active and passive trials leading to yes and no judgments. These were later averaged across participants to produce four grand averages (yes responses in passive trials, no responses in passive trials, yes responses in active trials, no responses in active trials) for each electrode. P3a and P3b components were obtained by averaging ERPs over 250-350 and 300-600 ms time intervals, respectively. We performed a statistical analysis focusing on the P3 electrode and across the electrodes included in the corresponding time window ROI.

## Results

We first report the analysis of behavioral data on this novel self-attribution judgment task. We expected judgment of agency to depend on the similarity between the displayed image and the actual participant drawing (“sameness” parameter, controlled by the experimenter), following a sigmoidal curve where larger sameness leads to higher odds of accepting the drawing as their own (Farrer et al., 2013; Kühn et al., 2011). Following the signal detection theory, we parametrized the sigmoidal relationship using boundary and sensitivity parameters (see Methods). The boundary determines the sameness value where the participant is equally likely to respond ‘yes’ or ‘no’: a low boundary means an overall larger tendency to self-attribute drawings, while a high boundary captures a bias towards ‘no’ responses (Figure 2A left panel). The sensitivity parameter captures how much the participant’s decision is influenced by sensory information: low/high sensitivity corresponds to shallow/steep psychometric curves, respectively (Figure 2A right panel). Psychometric curves were fit for each participant in both passive and active conditions. The average psychometric curve looked similar between active and passive conditions, suggesting that attribution judgments on own drawings and third-person drawings relied largely on common mechanisms (Figure 2B).

We investigated attribution judgements further by introducing a novel modelling framework allowing to regress the impact of different variables separately on boundary and sensitivity (see Methods; Figure 2C-D). The variables we studied were feedback on the current trial (positive/negative), negative feedback on the previous trial (previous error), drawing difficulty (i.e. target length) and drawing precision. This analysis revealed subtle effects of those variables on self-attribution judgments. We expected positive/negative feedback to lower/increase the value of the decision threshold, respectively, serving a self-serving bias (Bandura, 1999; Beyer et al., 2017). However, this effect was significant in passive trials only (Figure 2D; t(20)=-3.38, FDR corrected p=0.008, 95% CI=[-0.017, -0.004], Cohen d=-0.74 for passive trials; t(20)=-0.87, FDR corrected p=0.5, 95% CI=[-0.012, 0.005], Cohen_d=-0.19 for active trials). The effects of feedback were rather observed on the sensitivity to distortion: positive feedback increased the sensitivity of judgments to drawing distortion, while negative feedback decreased it. This was visible as positive significant weights for feedback on sensitivity, on both passive and active trials (t(20)=5.13, FDR corrected p=0.0001, 95% CI=[0.002, 0.004], Cohen_d = 1.12 for active trials; t(20)=5.8, FDR corrected p=0.00005, 95% CI=[0.001, 0.003], Cohen_d = 1.26 for passive trials). Previous errors also increased the sensitivity to distortion, suggesting that errors change how subsequent sensory information shapes agency judgments rather than simply biasing these judgments. This effect was significant only in the passive condition (t(20)=0.9, FDR corrected p=0.37, 95% CI=[-0.000, 0.001], Cohen_d = 0.2 for active trials; t(20)=2.92, FDR corrected p=0.02, 95% CI=[0.000, 0.001], Cohen_d = 0.637 for passive trials). Finally, to address our alternative hypotheses regarding how active control biases agency judgments, we tested any difference in the baseline threshold and baseline sensitivity between active and passive conditions (Figure 2C). The threshold was lower in active trials, i.e. participants after drawing were more likely to judge a drawing as theirs than to attribute a drawing to the ghost after they watched ‘it’ draw (Farrer et al., 2013). However, this effect did not reach significance (p=0.053). This effect is also visible in the small difference between average psychometric curves in Figure 2B. By contrast, the baseline sensitivity of judgments to drawing distortion did not vary significantly between the passive and active conditions (t(20)=0.15, p=0.88), contrary to the predictions of the sharpening hypothesis of action control.

ERP analysis revealed distinct temporal and spatial patterns of brain activity associated with agency judgments across active and passive conditions (Figure 3). The electrodes showing significant task-related effects in the P3a (250–350 ms) and P3b (300–600 ms) windows were distributed over centro-parietal regions (Figure 3A). In all of these electrodes the corresponding P3 component was larger in the active compared to passive conditions. These significant electrodes were used to define the ROIs for subsequent analyses (see Materials and methods). Grand-average ERPs within these ROIs showed clear sustained differences between responses (Figure 3B). Specifically, in active trials, the ERP grand averages for “No” responses showed larger amplitude deflections compared to “Yes” responses, in both the P3a and P3b components of P300. This suggests enhanced neural processing when participants did not recognize drawings as their own, consistent with findings in the auditory domain where similar effects have been observed (Kühn et al., 2011). Passive trials showed smaller amplitude differences, potentially reflecting weaker mismatch signals when judgments do not relate to the outcomes of the participant’s own actions.

**Figure 3.**
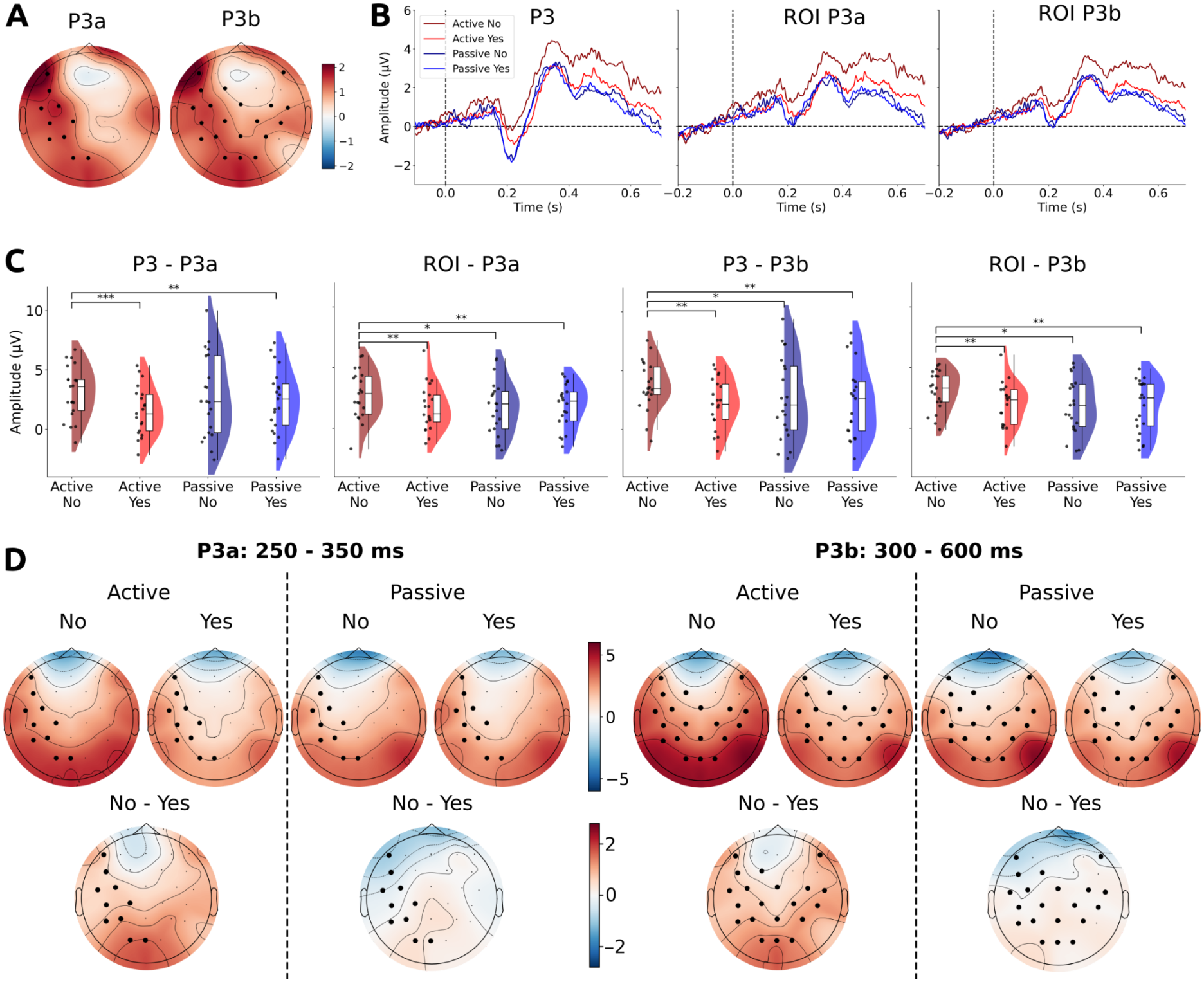
P300 effects associated with agency judgements. **A.** Scalp distribution of the fixed-effect estimates (β coefficients) for the main effect of task obtained from linear mixed-effects models fitted at each electrode and time window (EEG ∼ task × response + (1|participant)). Black dots indicate electrodes showing a significant effect of task (p < 0.05); these electrodes were used to define the regions of interest (ROIs) for the subsequent analyses in each time window**. B.** Grand-average ERP waveforms at P3 channel (left) and ROIs P3a (middle) and P3b (right) for the four experimental conditions (Active No, Active Yes, Passive No, and Passive Yes). **C.** Raincloud graphs showing ERP amplitude for each experimental condition in the 250-350 ms time window for P3 electrode (left) and P3a ROI (middle-left) and in 300-600 ms time window for P3 electrode (middle-right) and P3a ROI (right). Asterisks denote significant post-hoc pairwise t-tests. **D.** Scalp topography maps showing the spatial distribution of EEG activity for each condition (top) and the differences between No and Yes responses for Active and Passive conditions in the 250-350 ms (left) and the 300-600 ms (right) time windows. Black dots represent the location of each ROI.

To formally test this effect, we fitted linear mixed-effects models to the mean amplitudes within each ROI. In both time windows, we found a significant main effect of task (P3a: β = 1.11, p = 0.0009; P3b: β = 1.24, p = 0.00004) as well as a significant Task × Response interaction (P3a: β = -1.08, p = 0.011; P3b: β = -0.85, p = 0.026). Thus, the difference between Yes and No judgments depended on whether participants were evaluating the outcome of their own actions. Consistent with this interaction, post-hoc comparisons revealed that amplitudes were significantly greater for No responses in active conditions than for the other three conditions in both time windows (all p < 0.02; Figure 3C and Supplementary Table). The same pattern emerged when analyses were restricted to electrode P3.

Scalp topography maps (Figure 3D left) in the 250–350 ms window highlighted the spatial distribution of EEG activity, with stronger activation in parietal regions for active trials, consistent with the role of the posterior parietal cortex in agency attribution (Chambon et al., 2013, 2015). The difference maps (No vs. Yes responses) further revealed that active trials elicited more pronounced activity in left parietal electrodes, while the difference in passive trials showed weaker and more spatially diffuse patterns. These differences persisted in the 300–600 ms window (Figure 3D right), suggesting that the selective difference for judgments of one’s own actions encompass both P3a and P3b components.

Finally, we tested for a possible relationship between behavioral and neural signatures of SoA judgements. Specifically, we correlated across participants, on one hand the difference evoked potential between the yes and no responses (either in P3a and P3b, and in active or passive trials), taken as a neural marker of SoA judgment; on the other hand the baseline sensitivity of attribution judgements to drawing distortion, in the corresponding condition (active/passive; estimated for each participant from the signal detection theory regression models, Figure 2C), taken as a behavioral signature of SoA. The results shown in Supplementary Figure show a positive trend between P3a amplitudes and behavioral performance in the active condition. At electrode P3, larger P3a amplitudes tended to be associated with better discrimination of authorship (Pearson’s r=0.33, p=0.07). A similar trend was observed when amplitudes were averaged across the ROI (*r* = 0.24, *p* = 0.15). This non-significant trend may hint that participants with larger P3a responses to images differing from their own drawings tend to discriminate better the authorship of these images based on these deviations. This relationship was not present in passive trials (r_P3_=-0.19, p_P3_=0.8, r_ROI_=-0.37, p_ROI_=0.95), suggesting that active engagement strengthens the link between neural activity and acuity of agency judgments.

## Discussion

This study introduces a novel behavioral paradigm for investigating the sense of agency under complex action-outcome contingencies. Whereas earlier drawing-based studies used relatively simple trajectories connecting two endpoints (Farrer & Frith, 2002; Fourneret & Jeannerod, 1998), our task required participants to execute a coordinated sequence of movements to reproduce a complex character. Parametric distortion of the displayed drawing allowed us to quantify how discrepancies between the produced and displayed drawings influenced agency attributions, and how these judgments varied with feedback and drawing authorship (self versus external agent). A further advantage of the paradigm is that, unlike many previous approaches, it does not require complex settings to distort participant movements. Instead, it can be run on a standard touchscreen and readily deployed both inside and outside the laboratory using mobile phones or tablets.

We first observed that participant’s attribution judgments varied lawfully with the degree of distortion between the original drawing (produced either by the participant or by the ghost) and the image displayed after a delay, yielding a classical psychometric curve (Figure 2A-B). Comparable psychometric curves have been reported in simpler tasks using temporal or spatial manipulations of actions outcome (Farrer et al., 2013). These findings support the hypothesis that the sense of agency arises retrospectively when an observed outcome matches the outcome predicted by the action (Blakemore et al., 2000; Frith et al., 2000). Such a comparison depends on a well-calibrated forward model capable of computing the predicted outcome from any given action. In the present task, we observed the same type of psychometric relationship between image distortion and attribution judgments. This observation suggests that participants could integrate a complex sequence of motor signals to reconstruct an internal representation of the drawing they had produced - a predictive ability previously thought to be limited in humans (Fourneret & Jeannerod, 1998) -, retain this representation in short-term memory across the delay, and compare it with the displayed image. Coordinating these operations constitutes a highly non-trivial task (Lake et al., 2017).

Beyond this basic relationship between distortion and attribution judgments, our novel task revealed a pattern consistent with earlier evidence that people are more likely to attribute an outcome to an action they performed themselves than to the same action performed by someone else (Farrer et al., 2013). However, this effect did not remain significant after correction for multiple comparisons. In the original study, participants judged whether a button press - which they either executed themselves or passively observed - caused the subsequent appearance of a visual stimulus. Whereas our task manipulated the spatial correspondence between action and outcome, Farrer et al. manipulated their temporal correspondence by varying the delay between the button press and stimulus onset.

Participants showed a stronger tendency to associate the action with the outcome in the active condition than in the passive-observation condition. The convergence between these findings raises a mechanistic question: does performing an action increase sensitivity to action-outcome evidence, or does it instead shift the criterion for attributing agency?

One possibility is that active control sharpens expected sensory representations or amplifies decision-relevant evidence (Appelhoff et al., 2022; Yon et al., 2018); similarly, prior choices can selectively increase the weight of choice-consistent evidence (Talluri et al., 2018). Such mechanisms predict greater evidence sensitivity under active control. Alternatively, control may stabilize prior beliefs or shift the decision criterion without changing evidence sensitivity (Weiss et al., 2021). To arbitrate between these possibilities, we developed a novel class of regression models grounded in signal detection theory. This approach separately estimates how cognitive factors affect the general tendency to accept authorship of the drawing (the attribution criterion or threshold) and how strongly judgments track the similarity between the original and displayed drawings (sensitivity). In our data, group-average psychometric slopes were similar across the active and passive conditions, whereas the criterion showed a non-significant active-passive shift. The present evidence therefore does not support a robust sharpening effect of active control, but is more compatible with a (modest) criterion shift.

Applying the same framework to feedback revealed a different pattern. Contrary to our expectations (Bandura, 1999; Beyer et al., 2017), feedback did not primarily produce a robust shift in the attribution criterion. Positive feedback tended to promote self-attribution, but this effect reached significance only in passive trials (Figure 2C). This relatively weak effect may reflect individual differences in prior beliefs that participants maintain about whether the ‘ghost’ draws better or worse than themselves (Dorfman et al., 2019). Instead, binary feedback primarily modulated the sensitivity to action-outcome mismatch in both active and passive conditions: attribution judgments were more sensitive to mismatch upon receiving a positive reward and less sensitive upon receiving a negative reward (Figure 2C). In active trials, this association could partly reflect a common influence of task engagement on both performance and sensitivity: when subjects were less engaged, their drawings may have been less precise, making negative feedback more likely, and they may also have attended less closely to discrepancies between the original and displayed drawings. However this cannot explain the effect in passive trials, where binary feedback was assigned randomly. It remains possible that feedback itself altered subsequent attention in both conditions. Further work will be needed to determine whether feedback changes the weighting of action-outcome evidence directly or indirectly though fluctuations in attention.

Previous-trial errors produced a dissociation similar to that observed for current-trial feedback. Using intentional binding as an implicit marker of sense of agency, Di Costa et al. reported enhanced sense of agency on the trial following an error, a phenomenon they termed the post-error agency boost (Di Costa et al., 2018). In our task, however, previous errors did not affect attribution bias. Instead, estimated sensitivity to action-outcome similarity increased following an error in both the active and passive conditions, although this increase reached statistical significance only in the passive condition. One possible interpretation is that errors trigger a transient increase in performance monitoring and attentional allocation (Ridderinkhof et al., 2004). Rather than changing participants’ general tendency to claim authorship of a drawing, previous errors may enhance the processing of task-relevant evidence, leading participants to rely more strongly on the similarity between the original and displayed drawings when forming agency judgments.

At the neural level, we observed enhanced P3a and P3b responses when participants judged that the displayed drawing did not correspond to the outcome of their own action (Figure 3). This finding is consistent with previous evidence linking parietal activity and P300 components to the detection of discrepancies between intended and observed action consequences (Bednark & Franz, 2014; Kühn et al., 2011; Wen et al., 2017). Importantly, our results extend these observations to a substantially more complex and naturalistic task, in which participants evaluated drawings generated through an extended sequence of motor actions rather than simple sensory consequences occurring immediately after a button press (Figure 1). The fact that these effects emerged primarily in active trials is particularly informative. The active and passive conditions shared most of the cognitive operations required by the task, including visual processing of the drawing, maintenance of its representation in memory, comparison of that representation with the displayed image, and production of an explicit attribution judgment. Despite this overlap, enhanced P300 responses for “No” judgments emerged primarily when participants evaluated the consequences of their own actions (Figure 3B-D). This pattern suggests that the observed neural activity is unlikely to reflect perceptual mismatch detection alone. Rather, it may index a loss of SoA when observed outcomes diverge from predictions generated by one’s own actions. Together, these findings support the idea that retrospective agency judgments rely on neural mechanisms that compare expected and observed action outcomes, and suggest that these mechanisms remain engaged even when actions are extended and action-outcome relationships are complex and delayed.

In summary, our results show that retrospective agency judgments in a naturalistic drawing task are shaped both by the similarity between expected and observed outcomes and by contextual factors including performance feedback on the current and preceding trials. Using a signal-detection-theory framework, we dissociated shifts in attribution criterion from changes in sensitivity to action-outcome mismatch, revealing that these components are differentially affected by active control, feedback and previous performance. At the neural level, enhanced P3a and P3b responses accompanied judgments that a displayed outcome was not self-generated, suggesting that neural mechanisms previously identified in simplified laboratory paradigms also operate during more complex and naturalistic behaviors. The selectivity of these neural responses to evaluating the consequences of self-generated actions suggest that they reflect a retrospective loss of agency, rather than simply encoding the incongruence between actions and outcomes. Together, these findings bridge computational, behavioral, and neural accounts of the sense of agency, and provide a framework for studying how agency emerges in real-world interactions.

## Data and code availability

Data and code shared in our repository https://osf.io/qz8j4.

## Acknowledgments

This work is supported by Bial Foundation (grant #300/22) and the Spanish State Research Agency, through the Severo Ochoa and María de Maeztu Program for Centers and Units of Excellence in R&D (CEX2020-001084-M). V.C. is supported by the Agence Nationale de la Recherche (grant ANR-19-CE37-0014-01; grant ANR-22-CE28-0001). We thank Mireia Torralba, Xavi Mayoral and Silvia Blanch from the Center for Brain and Cognition (UPF) for helping with the experimental set-up and preprocessing of EEG. We thank the CERCA Programme/Generalitat de Catalunya for institutional support.

## References

Adam, V., & Hyafil, A. (2020). Non-linear regression models for behavioral and neural data analysis. arXiv Preprint arXiv:2002.00920. https://arxiv.org/abs/2002.00920

Appelhoff, S., Hertwig, R., & Spitzer, B. (2022). Control over sampling boosts numerical evidence processing in human decisions from experience. *Cerebral Cortex (New York*, N.Y*. :* 1991), *33*(1), 207–221.

Bandura, A. (1999). Moral disengagement in the perpetration of inhumanities. Personality and Social Psychology Review : An Official Journal of the Society for Personality and Social Psychology, Inc, 3(3), 193–209.

Bednark, J. G., & Franz, E. A. (2014). Agency attribution: event-related potentials and outcome monitoring. Experimental Brain Research, 232(4), 1117–1126.

Beyer, F., Sidarus, N., Bonicalzi, S., & Haggard, P. (2017). Beyond self-serving bias: diffusion of responsibility reduces sense of agency and outcome monitoring. Social Cognitive and Affective Neuroscience, 12(1), 138–145.

Blakemore, S. J., Wolpert, D., & Frith, C. (2000). Why can’t you tickle yourself? Neuroreport, 11(11), R11–R16.

Chambon, V., Moore, J. W., & Haggard, P. (2015). TMS stimulation over the inferior parietal cortex disrupts prospective sense of agency. Brain Structure & Function, 220(6), 3627–3639.

Chambon, V., Wenke, D., Fleming, S. M., Prinz, W., & Haggard, P. (2013). An online neural substrate for sense of agency. Cerebral Cortex (New York, N.Y. : 1991), 23(5), 1031–1037.

da Fonseca, M., & Hyafil, A. (2024). [experimental protocol] Self-attribution task: An electroencephalography study of sense of agency [Dataset]. Center For Open Science. https://osf.io/hxcmd

David, N., Cohen, M. X., Newen, A., Bewernick, B. H., Shah, N. J., Fink, G. R., & Vogeley, K. (2007). The extrastriate cortex distinguishes between the consequences of one’s own and others’ behavior. NeuroImage, 36(3), 1004–1014.

David, N., Newen, A., & Vogeley, K. (2008). The “sense of agency” and its underlying cognitive and neural mechanisms. Consciousness and Cognition, 17(2), 523–534.

Di Costa, S., Théro, H., Chambon, V., & Haggard, P. (2018). Try and try again: Post-error boost of an implicit measure of agency. Quarterly Journal of Experimental Psychology (2006), *71*(7), 1584–1595.

Dorfman, H. M., Bhui, R., Hughes, B. L., & Gershman, S. J. (2019). Causal Inference About Good and Bad Outcomes. Psychological Science, 30(4), 516–525.

Farrer, C., Frey, S. H., Van Horn, J. D., Tunik, E., Turk, D., Inati, S., & Grafton, S. T. (2008). The Angular Gyrus Computes Action Awareness Representations. Cerebral Cortex, 18(2), 254–261.

Farrer, C., & Frith, C. D. (2002). Experiencing oneself vs another person as being the cause of an action: the neural correlates of the experience of agency. NeuroImage, 15(3), 596–603.

Farrer, C., Valentin, G., & Hupé, J. M. (2013). The time windows of the sense of agency. Consciousness and Cognition, 22(4), 1431–1441.

Fourneret, P., & Jeannerod, M. (1998). Limited conscious monitoring of motor performance in normal subjects. Neuropsychologia, 36(11), 1133–1140.

Frith, C. D., Blakemore, S. J., & Wolpert, D. M. (2000). Abnormalities in the awareness and control of action. Philosophical Transactions of the Royal Society of London. Series B, Biological Sciences, 355(1404), 1771–1788.

Haggard, P. (2017). Sense of agency in the human brain. Nature Reviews. Neuroscience, 18(4), 196–207.

Haggard, P., & Tsakiris, M. (2009). The experience of agency. Current Directions in Psychological Science, 18(4), 242–246.

Knyazev, G. G. (2013). EEG correlates of self-referential processing. Frontiers in Human Neuroscience, 7, 264.

Kühn, S., Nenchev, I., Haggard, P., Brass, M., Gallinat, J., & Voss, M. (2011). Whodunnit? Electrophysiological correlates of agency judgements. PloS One, 6(12), e28657.

Lake, B. M., Ullman, T. D., Tenenbaum, J. B., & Gershman, S. J. (2017). Building machines that learn and think like people. The Behavioral and Brain Sciences, 40, e253.

Lange, K., Kühn, S., & Filevich, E. (2015). Correction: “Just Another Tool for Online Studies” (JATOS): An Easy Solution for Setup and Management of Web Servers Supporting Online Studies. PloS One, 10(7), e0134073.

Linser, K., & Goschke, T. (2007). Unconscious modulation of the conscious experience of voluntary control. Cognition, 104(3). 10.1016/j.cognition.2006.07.009

Moore, J. W. (2016). What Is the Sense of Agency and Why Does it Matter? Frontiers in Psychology, 7, 1272.

Nahab, F. B., Kundu, P., Gallea, C., Kakareka, J., Pursley, R., Pohida, T., Miletta, N., Friedman, J., & Hallett, M. (2011). The neural processes underlying self-agency. Cerebral Cortex (New York, N.Y. : 1991), 21(1), 48–55.

Oostenveld, R., Fries, P., Maris, E., & Schoffelen, J.-M. (2011). FieldTrip: Open source software for advanced analysis of MEG, EEG, and invasive electrophysiological data. Computational Intelligence and Neuroscience, 2011, 156869.

Ridderinkhof, K. R., van den Wildenberg, W. P. M., Segalowitz, S. J., & Carter, C. S. (2004). Neurocognitive mechanisms of cognitive control: the role of prefrontal cortex in action selection, response inhibition, performance monitoring, and reward-based learning. Brain and Cognition, 56(2), 129–140.

Sandler, M., Howard, A., Zhu, M., Zhmoginov, A., & Chen, L.-C. (2018). MobileNetV2: Inverted residuals and linear bottlenecks. 10.48550/ARXIV.1801.04381

Sato, A. (2009). Both motor prediction and conceptual congruency between preview and action-effect contribute to explicit judgment of agency. Cognition, 110(1), 74–83.

Synofzik, M., Vosgerau, G., & Newen, A. (2008). Beyond the comparator model: a multifactorial two-step account of agency. Consciousness and Cognition, 17(1), 219–239.

Synofzik, M., Vosgerau, G., & Voss, M. (2013). The experience of agency: an interplay between prediction and postdiction. Frontiers in Psychology, 4, 127.

Talluri, B. C., Urai, A. E., Tsetsos, K., Usher, M., & Donner, T. H. (2018). Confirmation Bias through Selective Overweighting of Choice-Consistent Evidence. Current Biology: CB, 0(0). 10.1016/j.cub.2018.07.052

Weiss, A., Chambon, V., Lee, J. K., Drugowitsch, J., & Wyart, V. (2021). Interacting with volatile environments stabilizes hidden-state inference and its brain signatures. Nature Communications, 12(1), 2228.

Wen, W., Yamashita, A., & Asama, H. (2017). Measurement of the Perception of Control during Continuous Movement using Electroencephalography. Frontiers in Human Neuroscience, 11, 392.

Yon, D., Gilbert, S. J., de Lange, F. P., & Press, C. (2018). Action sharpens sensory representations of expected outcomes. Nature Communications, 9(1), 4288.

Zito, G. A., Wiest, R., & Aybek, S. (2020). Neural correlates of sense of agency in motor control: A neuroimaging meta-analysis. PloS One, 15(6), e0234321.

