## Supplementary material for "Behavioral and neural signatures of sense of agency with naturalistic action-outcome contingencies"

| | | Condition | Active-No vs. Active-Yes | Active-No vs. Passive-No | Active-No vs. Passive-Yes |
|---|---|---|---|---|---|
| P3 | P3a | t | 4.76 | 1.63 | 3.5 |
| | | p | 0.0001 | 0.12 | 0.002 |
| | | CI 95% | [0.78, 2.01] | [-0.25, 2.11] | [0.43, 1.71] |
| | | Cohen d | 1.04 | 0.36 | 0.76 |
| | P3b | t | 3.61 | 2.58 | 2.85 |
| | | p | 0.002 | 0.02 | 0.01 |
| | | CI 95% | [0.51, 1.92] | [0.28, 2.66] | [0.43, 2.79] |
| | | Cohen d | 0.79 | 0.56 | 0.62 |
| ROI average | P3a | t | 3.83 | 2.12 | 2.85 |
| | | p | 0.001 | 0.047 | 0.009 |
| | | CI 95% | [0.5, 1.71] | [0.01, 2.13] | [0.25, 1.59] |
| | | Cohen d | 0.84 | 0.46 | 0.62 |
| | P3b | t | 3.8 | 2.35 | 2.9 |
| | | p | 0.001 | 0.03 | 0.01 |
| | | CI 95% | [0.48, 1.66] | [0.14, 2.36] | [0.36, 2.24] |
| | | Cohen d | 0.82 | 0.51 | 0.63 |

***Supplementary Table: Post-hoc comparisons following the Task × Response interaction.*** *Results of paired-samples t-tests comparing amplitudes in the Active-No condition against the remaining experimental conditions (Active-Yes, Passive-No, and Passive-Yes). Analyses were conducted for electrode P3 and for ROI-averaged amplitudes in the P3a (250–300 ms) and P3b*

*(300–600 ms) time windows. Reported values correspond to t-statistics, associated p-values, intervals of confidence (95%) and effect size (Cohen d).*

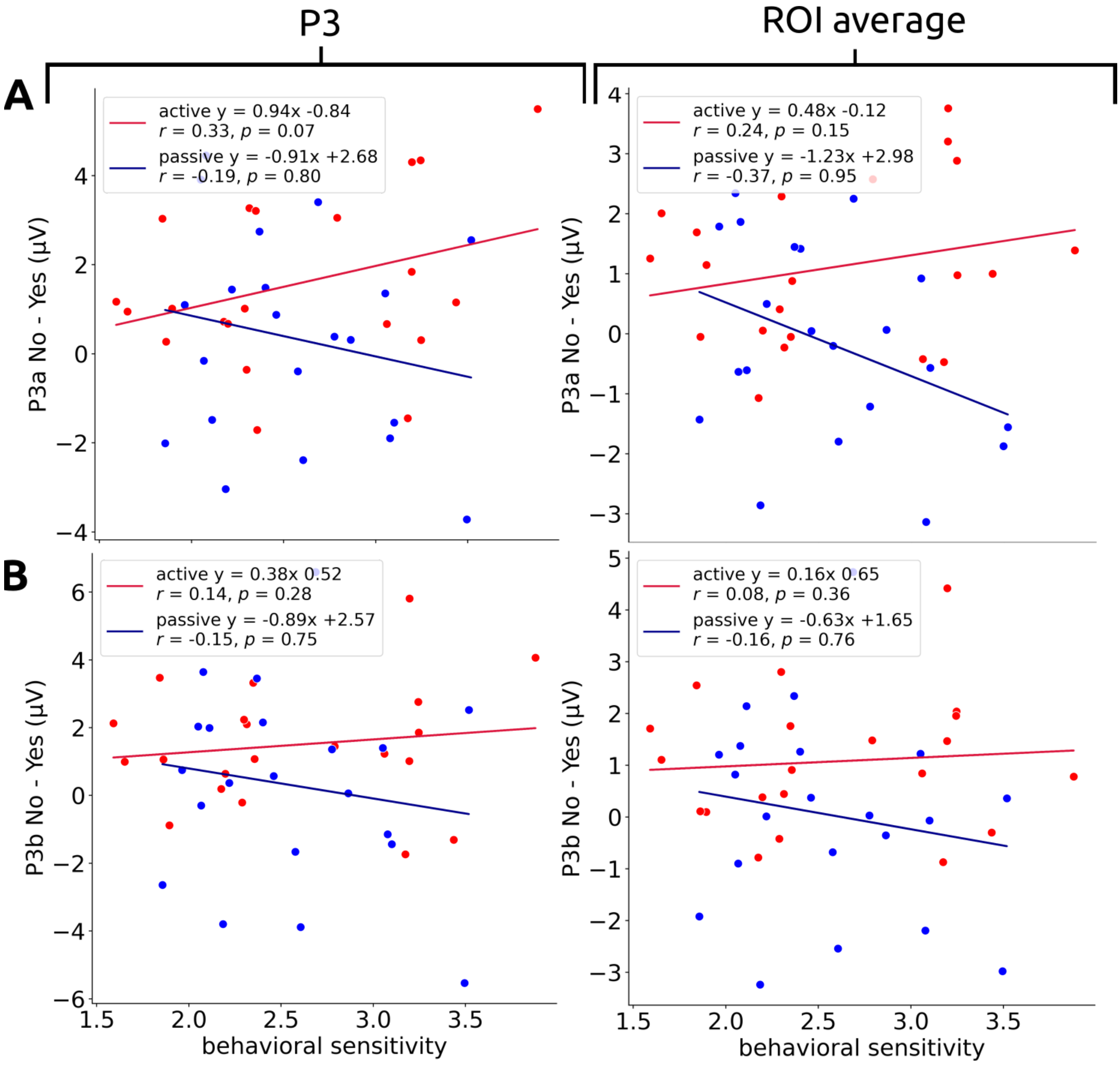


***Supplementary Figure:*** *Linear regression illustrating the relationship between the amplitude of the difference No-Yes responses in Active (red line) and Passive (blue line) trials for P3 electrode (left) and each ROI average (right) vs. sensitivity weights from signal detection theory regression analysis, for P3a (top) and P3b (bottom) time windows. Each point represents a participant. Reported p-values correspond to one-tailed Pearson correlation tests (alternative hypothesis: positive association).*
